# Meniscus elevation measurement of volumes in microplates: accuracy and precision

**DOI:** 10.64898/2026.12.09.772654

**Authors:** Joseph Pisano, Hans-Christian Luedemann

## Abstract

Volume errors in microplates affect downstream results and are often difficult to detect. Meniscus elevation measurement determines the volume in every well of a plate without the need for dye or contact with the sample: low-coherence interferometry, at near-infrared wavelengths chosen to minimize the risk of photodamage, measures the elevation of the liquid surface, and a calibration for the plate type and liquid converts it to volume. The method was tested against four references that rest on different physical principles, and its precision by repeated reads. Gravimetry: for each of five plates of one 96-well type, a calibration built on the others predicted the mean volume of every fill level, over 84–350 µL, to within 0.57%. Simulated dispenses of known volume: steel balls of 1.02 to 10.89 µL, added to filled wells and referenced to untouched wells, were measured with mean errors of −0.43% to +2.79% of their volume on three plate types. Photometry: the slope of absorbance against meniscus elevation had a coefficient of variation of 0.19% across 96 wells. Simulated liquid surface of known elevation: on a fused quartz plate, read dry, the plate-mean error of the elevation reading was +0.05 µm (standard deviation 3.9 µm) over 240 reads on 70 different days in a 285-day period. Precision: on two further instruments, repeated reads of each well of a plate left in place had a robust standard deviation of 25, 9.5 and 4.7 nL on 96-, 384- and 1536-well plates. Calibrations are specific to plate type and liquid; gravimetric accuracy was tested on plate means, not single wells. The largest mean elevation error on the simulated surface is 0.18% of the volume of a half-filled well of the 96-well type, smaller than the typical plate offset in gravimetry: accuracy is set mainly by the plate and how it was filled and weighed, not by the elevation reading. The method can verify the mean volume of a plate to within 1%, and can measure volumes dispensed into individual wells, with a robust standard deviation of 44 nL for additions of about 1 µL, without dye, contact or a balance.

## Introduction

An error in the volume dispensed into a microplate well is usually not detected where it occurs. It is carried into every concentration derived from that well and surfaces later, as a result that does not make sense or as scatter that widens the uncertainty of the experiment, after the reagents and time have been spent. Laboratories therefore verify the performance of their liquid handlers [1], and doing so as a matter of course reveals drift over time and differences between channels [2]. Verification is periodic, though: the volumes dispensed between two verifications go unmeasured, and an error that occurs only intermittently can escape verification altogether. The methods available for liquid handler verification were reviewed recently [3].

Gravimetry is the reference: ISO 8655-6 defines the gravimetric reference procedure for piston-operated volumetric apparatus [4], and robotic liquid handlers are calibrated the same way [5]. A balance, however, weighs the whole plate. It returns the mean volume per well, not the volume in any one well, and it cannot follow the volume in individual wells over the course of time or through sequential volume additions or removals. Photometric methods resolve wells: the photometric reference procedure is standardized in ISO 8655-8 [6], and dual-dye ratiometric photometry measures the volume delivered by every channel of a multichannel device, in 96-well and higher-density plates [7,8]. These methods measure a dye solution prepared for the purpose rather than an actual assay’s liquid with its unique physico-chemical properties, and each check is a procedure of its own, run on a dedicated plate: gravimetry resolves individual channels only on multichannel pipette calibration balances, which weigh each channel of a pipette of up to 12 channels in turn [9], while weighing a whole plate is fast but reports only the mean [3]. Photometry needs dye solutions prepared, dispensed, mixed and read [7,8]. Acoustic liquid handlers audit the liquid in their source wells without contact and without additives, a secondary feature limited to a few plate types and sample matrices [3,10]. Ultrasonic volume readers rely on the time of flight of a pulse of ultrasound to and from the liquid surface and resolve volume changes in the sub-10 µL range [3].

Meniscus elevation measurement determines the volume in each well from the elevation of the liquid surface, measured without contact by low-coherence interferometry [11–13]. Nothing is added to the well and nothing is removed, so the liquid measured is the assay’s own, in the user’s own plate. A plate can therefore be read at any step of a workflow, in process, and read again, so the same wells can be followed through dispenses, additions and evaporation, which proceeds unevenly across a plate [14]. Near-infrared wavelengths were chosen to minimize the risk of photodamage to samples. Each read can cover every well of the plate or a subset of interest; in this work consecutive reads of a 96-well plate were 1.0 min apart, with no dye, dilution series, standard curve or weighing in between. Elevation is converted to volume by a calibration for the plate type and liquid, made once for each combination. An earlier report described the principle and compared it with gravimetry [11].

This paper characterizes the method as it is used and compares it against references that rest on different physical principles. Gravimetry on held-out fill levels and on entire held-out plates tests how well a calibration performs out of sample. Repeated reads give the read-to-read precision of every well, separated from evaporation between reads. Steel balls of known volume, added to prefilled wells and referenced to untouched wells on the same plate, test how well a small change in one well can be measured, independently of gravimetry. Photometry compares the elevation measured by the instrument with an independent optical method that relies on path length; in a microplate well, path length and meniscus elevation differ by the elevation of the well bottom. A fused quartz plate of known surface elevation, read dry, tests the elevation reading alone, with no liquid and no calibration.

## Materials and Methods

### Principle of measurement

Meniscus elevation measurement determines the volume of liquid in a well from the elevation of the liquid’s free surface. For every well of a plate, the instrument measures the elevation of the liquid surface above a fixed reference by low-coherence interferometry and reports one elevation per well; the method is described in [12,13]. Elevations are reported in steps of 0.1 µm. Volume is calculated from the elevation of the filled well through a calibration for the plate type and liquid (see Calibration); no dye, reference standard or other additive is placed in the wells to facilitate the measurement.

### Instrumentation

Meniscus elevation measurements were performed on a VolumeSense® volumetric plate reader (Meniscense, Hudson, MA, USA). All measurements reported here were made on one instrument, except the repeat series of the precision measurements, which were read on two further instruments of the same model: one for the 96- and 384-well series, the other for the 1536-well series. For these repeat series, reads were started at fixed intervals through the instrument’s REST application programming interface, which is available to users of the instrument, with the plate left in the instrument throughout. Each read covers every well of the plate.

Plates were filled with a Multidrop Combi dispenser (Thermo Fisher Scientific) fitted with either a small or standard (large) tube cassette. On 96-well plates each plate row was filled by one of the cassette’s eight tubes; on 384-well plates each tube filled two adjacent rows, and on 1536-well plates four. Plates were weighed on a Mettler Toledo SAG285 analytical balance. Absorbance was read on a BioTek ELx800NB absorbance plate reader.

#### Plates

Thermo Fisher Nunc 269620 (96-well, flat bottom, clear polystyrene, non-treated); Corning 3695 (96-well half area, flat bottom); Greiner Bio-One 781101 (384-well, flat bottom, rounded square wells, clear polystyrene, standard surface); Labcyte C52621 (Beckman Coulter; Echo Qualified 1536-well low dead volume, square flat-bottom wells).

#### Liquids

Potassium phthalate buffer, pH 6.00 (potassium biphthalate 1.08%, sodium hydroxide 0.19%, water); TE buffer (10 mM Tris, 1 mM EDTA, pH 8.0); phosphate-buffered saline (PBS; 137 mM NaCl, 2.7 mM KCl, 10 mM Na_2_HPO_4_, 1.8 mM KH_2_PO_4_, pH 7.4); PBS with 1% v/v dimethyl sulfoxide (DMSO); and, for the photometric comparison, red and blue food coloring, each diluted in the potassium phthalate buffer.

#### Steel balls

52100 alloy steel balls (McMaster-Carr) of 2.75 mm (9292K109), 0.0833 in, that is 2.12 mm (9528K52), and 1.25 mm (9292K106) nominal diameter, for the Nunc 269620, Corning 3695 and Greiner 781101 runs respectively. A ball’s volume is *πd*^3^/6 of its nominal diameter *d*; the supplier’s diameter tolerance bounds it to within ±0.27%, ±0.36% and ±0.60% respectively.

### Calibration

#### Calibration model

The instrument reports the elevation *e*_m_ of the liquid surface in each well; the calibration converts it to volume. Its form follows from the geometry of a flat-bottom well with straight, tapered walls, a conical frustum of bottom radius *r_b_*, top radius *r_t_* and depth *H*, whose floor lies at elevation *e*_w_. At height *z* above the floor the well radius is

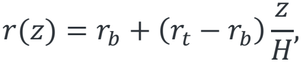

so the volume below a flat, horizontal surface at fill height *x* = *e*_m_ − *e*_w_ is

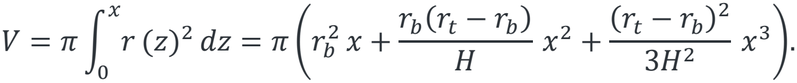

Substituting *x* = *e*_m_ − *e*_w_ and collecting terms gives a polynomial of at most third degree in the measured elevation,

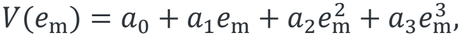

and a well of square cross-section gives the same form. The most parsimonious calibration model consistent with the geometry of the plate is therefore a cubic in *e*_m_. The surface of a liquid in a well is not a plane, and the coefficients are fitted to gravimetric volumes for each plate type and liquid rather than computed from nominal dimensions, so the departure of the surface from a plane, and of the well from its nominal geometry, enters the fitted coefficients. This derivation applies to wells whose cross-section keeps one form over the calibrated height; it does not apply to wells whose profile changes with height, such as those with a conical bottom.

#### Fitting

For each plate, the gravimetric volume at each fill level was regressed on the plate-mean elevation of that level by unweighted least squares. For the data shown here, levels below a meniscus elevation of 5.0 mm were excluded from fitting. Each calibration in Figure 1 was made on a previously unused plate. Supplementary Figure S1 illustrates the procedure.

**Figure 1:**
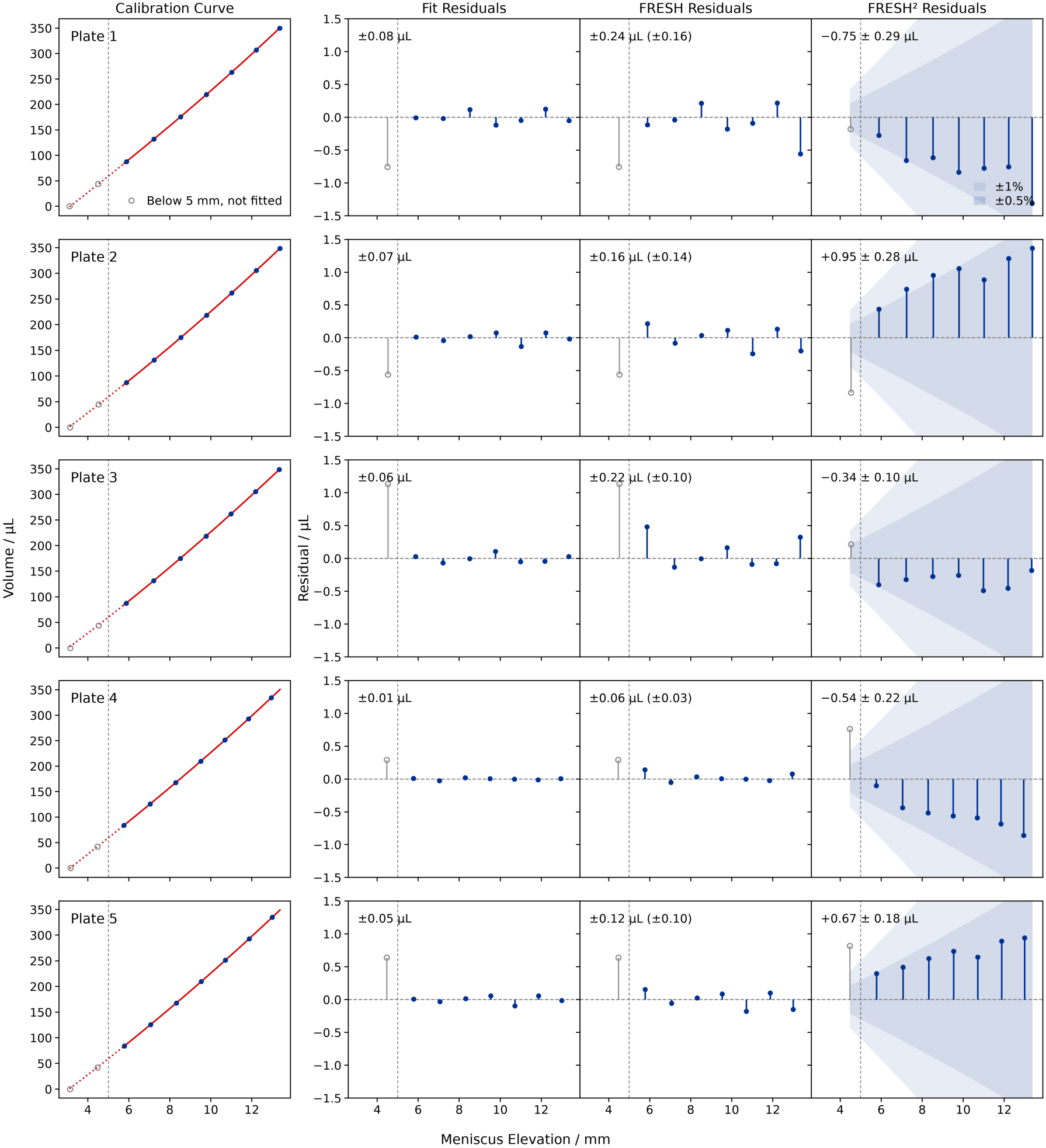
Calibration of meniscus elevation against gravimetric volume on 5 plates of one 96-well type (Thermo Fisher Nunc 269620, flat bottom), each filled with potassium phthalate buffer; one plate per row. Plate numbers do not follow measurement order; plates 1–3 were calibrated on the same day. Levels below a meniscus elevation of 5.0 mm (open gray: the empty plate and the lowest fill, 42–45 µL) are shown but not fitted, and are not included in any stated value; the calibrated range is 84–350 µL. **Calibration Curve:** plate-mean elevation at each fill level (points) and the plate’s own cubic fit (solid line), continued below the cutoff (dotted); the dashed vertical line marks the cutoff. **Fit Residuals:** fitted volume minus gravimetric volume; positive means the instrument reads high, as in every residual column. **FRESH Residuals** (Fit Reapplied to Excluded, Separate, Held-out data): each level predicted by a cubic fitted to the plate’s remaining levels; the lowest and highest fitted levels are then extrapolations, and the value in parentheses is the standard deviation over the interior levels only. The unfitted level has the same value in the Fit and FRESH columns, since neither fit includes it. **FRESH^2^ Residuals:** each level of the plate predicted by a cubic fitted to the other 4 plates pooled; the value is bias ± standard deviation. Shaded wedges mark ±1% and ±0.5% of volume. All ± values are population standard deviations (divisor n) of the residuals at the fitted levels.

### Reference methods

Four references were used: the mass of the liquid, steel balls of known volume, the absorbance of a dye, and a solid surface of known elevation.

#### Gravimetry

For each calibration, an empty plate was weighed and read, then filled in steps, with the plate weighed and read after each step. The mass per well at each step, *m*, is the plate’s mass gain divided by the number of wells; it is converted to volume as in ISO 8655-6 [4],

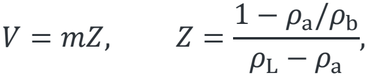

which corrects the balance reading for air buoyancy. Air conditions were not recorded during the calibrations, so the air density *ρ*_a_ was taken as a nominal 1.2 kg/m^3^ and the density of the balance’s reference weights *ρ*_b_ as the conventional 8000 kg/m^3^; with these values the buoyancy correction adds 0.1% to each volume. The liquid density *ρ*_L_ was measured for the pH 6 buffer and for TE by filling a graduated cylinder to its mark with each liquid and with deionized water, 3 to 4 fills each, and weighing it at a room temperature of 21.2 °C; each density is the liquid’s net mass over that of water, times the density of water at that temperature [15]. This gave 1003.4 ± 0.6 kg/m^3^ for the pH 6 buffer and 998.9 ± 1.0 kg/m^3^ for TE (standard errors). The density of PBS was not measured and was taken as 1000 kg/m^3^, and that of PBS with DMSO was calculated as 1001.0 kg/m^3^; the calibrations in these two liquids, made without the buoyancy correction, convert only the precision series of Figure 3, in which only their local slope enters. Each gravimetric volume is a plate mean, so each calibration point is the plate-mean elevation against the plate-mean volume. An error in *Z* would scale every gravimetric volume by the same factor: this does not change the comparisons between plates and fill levels, which are relative, or the comparison with photometry, which does not use volume, but it would shift every ball result by the same percentage, because a ball’s volume follows from its diameter alone.

**Figure 3:**
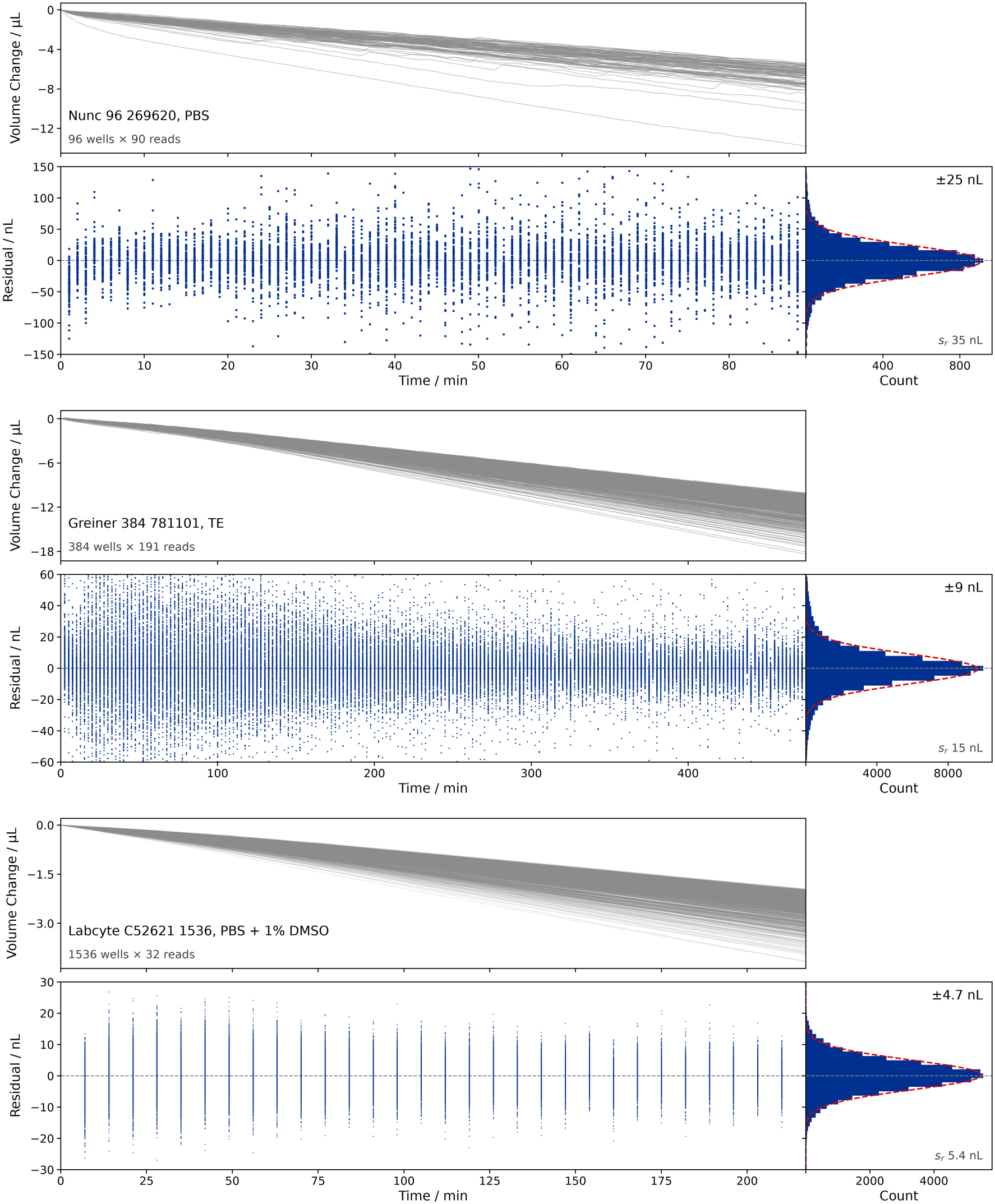
Read-to-read precision of repeated in-place meniscus elevation measurements on every well of three plates, each left in the instrument and read at fixed intervals under software control: Nunc 269620 (96 wells, PBS, initial mean volume 113 µL by calibration, 90 reads 1.0 min apart), Greiner 781101 (384 wells, TE buffer, 50 µL, 191 reads 2.5 min apart) and Labcyte C52621 (1536 wells, PBS with 1% DMSO, 4.6 µL, 32 reads 7.0 min apart). Every read of each series is included. **Upper panel of each block:** volume change of every well since the first read, one line per well; the decline is evaporation. **Lower panel, left:** residual of each read against the linear interpolation between the same well’s preceding and following reads, scaled to the standard deviation of a single read and converted to volume at the local slope of the calibration (see Data reduction), plotted at the time of the read. The first and last reads have no residual, giving 8,448, 72,576 and 46,025 values; on the 1536-well plate a further 55 are undefined because the read or a neighboring read returned no elevation for that well. **Lower panel, right:** histogram of all residuals, with a Gaussian of their median and robust standard deviation (dashed); bins 6.7, 3.2 and 1.4 nL. The ± value is that robust standard deviation; s_r_ is the repeatability standard deviation (see Data reduction). The standard deviation over all residuals, including the tails, is 35, 15 and 5.3 nL. Part of each residual is shared by all wells at the same read, seen as the offset of that read’s points from zero: the per-read plate mean has a standard deviation of 11, 3.8 and 1.1 nL, and without it the robust per-well standard deviation is 22, 8.5 and 4.6 nL. The residual axis differs between plates; no residuals were excluded: 61, 449 and 2 lie beyond ±150, ±60 and ±30 nL (largest 339, 207 and 32 nL), are not drawn, and are included in all statistics.

#### Steel balls

Plates were prefilled with potassium phthalate buffer (150, 100 and 50 µL per well for the Nunc 269620, Corning 3695 and Greiner 781101 plates) and read. The plate was removed from the instrument, one ball was dropped into each of a set of designated wells as a simulated dispense of known volume, and the plate was placed back into the instrument for the read; this was repeated for 6 balls per well; the other wells were left untouched as controls. Each plate type was run 3 times, each run on its own set of wells. Volumes were taken from the gravimetric calibration of the same plate type in the same liquid, so the balls test the calibration and play no part in it.

#### Photometry

A Nunc 269620 plate was filled in 8 steps: first 20 µL of dilute blue and 20 µL of dilute red food coloring per well, then 40 µL of dilute red food coloring per well at each later step. After each step the plate was shaken, read for absorbance at 490 nm, weighed and read on the instrument. Absorbance was blank-subtracted per well against a separate empty plate. The photometer reads every well independently and never entered the calibration. In a vertical-beam photometer, absorbance follows the Beer–Lambert law, *A* = *εcl*, where the path length *l* is the liquid height under the beam, *e*_m_ − *e*_w_. Each addition after the first carried red dye at the same dilution, so *A*_490_ rises in proportion to the liquid height, and a well’s cross-section affects absorbance and meniscus elevation alike; the spread of the per-well slopes therefore compares the two instruments well by well.

#### Verification plate

The verification plate is a solid block of fused quartz (Tosoh grade N) with the footprint of a microplate, 127.76 × 85.48 mm, and a thickness of 9 mm, optically polished on both faces, flat to about 5 waves per inch and with the faces parallel to within 30 arcseconds. The instrument reads its surface at each position as if it were a meniscus elevation in a microplate well, at 96 positions in the 96-well layout, so the plate serves as a simulated liquid surface of known elevation. Each position carries a reference elevation of the plate’s top surface, measured on a coordinate measuring machine; the plate-mean reference elevation is 9.03 mm. The instrument’s output file for each read lists, beside the measured elevation at each position, that position’s reference elevation. The plate was read dry, with no liquid, so no balance, density, dispenser or volume calibration enters the comparison. The error at a position is the measured minus the reference elevation, in µm; a read’s plate-mean error is the mean of the errors over its 96 positions, and its spread across the plate their standard deviation.

### Data reduction

#### Read-to-read precision

When a filled plate is read repeatedly, successive reads of a well are not replicates of one volume, because liquid evaporates between reads. Each interior read *y_j_* of a well, acquired at time *t_j_*, is therefore compared with the value interpolated linearly in time between the same well’s preceding and following reads:

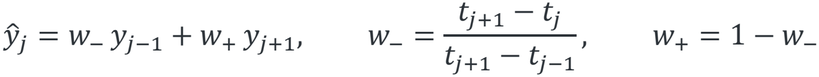

Using this approach, a linear change of volume with time cancels exactly, leaving in the residuals the instrument’s read noise and any other noise. If each read carries independent noise of standard deviation *σ*, the residual *e_j_* = *y_j_* − *ŷ_j_* combines the noise of three reads and has variance

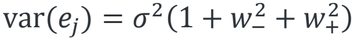

which exceeds *σ*^2^ by half for evenly spaced reads. Each residual is therefore divided by 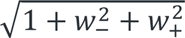, so that the scaled residuals have the standard deviation of a single read. The weights are computed from each read’s own time stamp, since the temporal spacing is not exactly even. Residuals are converted to volume at the local slope *dV*/*de*_m_ of the plate’s calibration in the same liquid. Precision is reported as the robust standard deviation of the scaled residuals, 1.4826 times their median absolute deviation, alongside the standard deviation of all residuals, which includes the tails. The repeatability standard deviation *s_r_* is the square root of the within-group mean square of a one-way analysis of variance with each well as a group [16], that is, the wells’ residual variances pooled with weights *n_i_* − 1, where *n_i_* is the number of residuals of well *i*; no well is excluded as an outlier. The repeatability limit, *r* = 2.8 *s_r_*, is the difference between two reads of a well that is exceeded with a probability of about 5% [16]. That guidance assumes replicates of the whole measurement; here only the read is repeated, not the filling of the plate, and neighboring residuals share reads, so *s_r_* and *r* describe the read alone.

## Results

### Accuracy

Meniscus elevation measurement was calibrated against gravimetric volume on 5 plates of one 96-well type (Thermo Fisher Nunc 269620, flat bottom) filled with potassium phthalate buffer, each filled in 8 steps, of which the upper 7, spanning 84–350 µL per well, were fitted (Figure 1). Levels with a plate-mean elevation below 5.0 mm were excluded from every fit (see Calibration). Because the gravimetric reference is a whole-plate mass, each calibration point is a plate mean, and each validation below leaves out a whole level or a whole plate, never a single well.

Each plate’s own cubic fit left residuals with a standard deviation of 0.01–0.08 µL. The fit is a lower bound on error and not a test of it, because the fit, by construction, conforms to the data and their errors to minimize least squares. A better test of a calibration is to use it to predict volumes that were not included in its own construction. We call this FRESH, for Fit Reapplied to Excluded, Separate, Held-out data, a form of leave-one-out cross-validation, and apply it in two steps of increasing difficulty.

In the first, FRESH (Supplementary Figure S2), one level at a time is left out and predicted from a cubic fitted to the plate’s remaining levels; this gave residual standard deviations of 0.06–0.24 µL. The resulting errors are larger for the lowest and highest levels: for these levels the fit uses the remaining levels and has no support at the level we predict, so it turns from an interpolation into an extrapolation, with a correspondingly larger error. Over the interior levels alone the standard deviation was 0.03–0.16 µL.

A more stringent test a working calibration faces is to apply it to a different plate, one that was not used in its construction. In this second test, FRESH^2^ (Supplementary Figure S3), for each plate we pooled the data from the other 4 plates and fitted a cubic. We then applied this fit to the held-out plate.

Under this procedure, all 35 held-out levels fell within ±1% of the gravimetric volume and 33 within ±0.5%; the largest deviation was 0.57%. The held-out error is mostly a constant offset per plate rather than scatter: the mean deviation of a plate ranged from −0.35% to +0.46% of volume, whereas the standard deviation about that mean within a plate was 0.07–0.12% of volume. The offset is positive on 2 plates and negative on 3, and differs in sign among plates 1–3, which were calibrated on the same day, so it is not a property of the session.

These tests establish that the calibration procedure, applied to a fresh plate of a given type and liquid, predicts held-out gravimetric volumes to within the deviations above. They do not show that a calibration transfers to another plate type or liquid; calibrations are specific to both by design. Nor can they reveal a bias in the gravimetric reference itself, since the predictions are scored against the same reference the calibration was built on. Agreement with a different reference that never entered the calibration is examined below.

Pooling the 5 plates gives one calibration for this plate type and liquid (Figure 2): 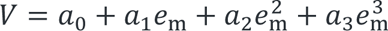 with *a*_0_ = −91.723, *a*_1_ = 28.803, *a*_2_ = 0.26461 and *a*_3_ = 0.003753 (*V* in µL, *e*_m_ in mm). Its residuals over all 35 fitted levels have a standard deviation of 0.57 µL, the largest 0.44% of volume. The residuals of the pooled fit are mostly the plate-to-plate offsets of Figure 1, which is why a calibration is quoted with its FRESH^2^ error, not with its own fit residuals.

**Figure 2:**
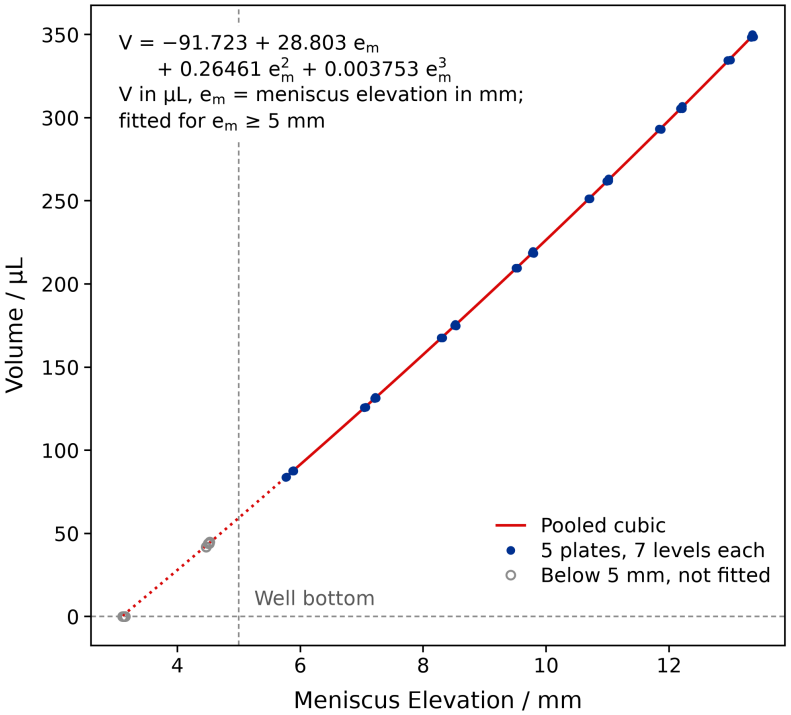
One calibration for one plate type and liquid: the cubic model (see Calibration) fitted to the fill levels of all 5 plates of Figure 1 together (Nunc 269620, potassium phthalate buffer; navy), with its equation; V in µL, e_m_ the meniscus elevation in mm. Levels below 5.0 mm (open gray: the empty plate and the lowest fill) are shown but not fitted; the fit is continued dotted below the cutoff. Dashed lines: the cutoff (vertical) and V = 0, the well bottom (horizontal). Coefficients as printed reproduce the fitted curve to within 0.007 µL. Residuals about the pooled fit have a population standard deviation of 0.57 µL; the largest is 0.44% of volume.

### Precision

Repeated reads of a well are not replicates of one volume, because the volume changes between them, mostly by evaporation. Precision was therefore measured on series in which one filled plate was left in the instrument and every well was read many times, at fixed intervals under software control: a Nunc 269620 plate (96 wells, PBS, about 113 µL per well, 90 reads 1.0 min apart over 89 min), a Greiner 781101 plate (384 wells, TE buffer, about 50 µL, 191 reads 2.5 min apart over 475 min) and a Labcyte C52621 plate (1536 wells, PBS with 1% DMSO, about 4.6 µL, 32 reads 7.0 min apart over 217 min) (Figure 3). Every read of each series was used. Volumes are from a gravimetric calibration of the same plate type in the same liquid. Each interior read was compared with the value interpolated in time between the same well’s preceding and following reads (see Data reduction), which removes the steady loss of volume to evaporation without fitting a model to it. That loss was faster in the outer rows and columns than in the interior on every plate: medians of 4.69 against 3.92 µL/h per well on the 96-well plate, 1.87 against 1.49 µL/h on the 384-well plate and 0.87 against 0.62 µL/h on the 1536-well plate.

The robust standard deviation of a single read was 25 nL on the 96-well, 9.5 nL on the 384-well and 4.7 nL on the 1536-well plate. The repeatability standard deviation, which includes the tails, was 35, 15 and 5.4 nL, giving repeatability limits of 99, 42 and 15 nL. Part of each residual is common to every well in the same read: the per-read plate mean varied with a standard deviation of 11, 3.8 and 1.1 nL, and without it the robust per-well standard deviation was 22, 8.5 and 4.6 nL. Instrument temperature rose during every series, from 28.7 to 34.9 °C, 27.0 to 38.1 °C and 35.3 to 42.9 °C. Between the first and the last 20% of the reads, the robust spread across wells within a read rose from 18 to 23 nL on the 96-well plate and fell from 16 to 5.6 nL and from 6.7 to 3.6 nL on the 384- and 1536-well plates. These are repeatabilities with the plate left in place; reseating between reads is examined with the untouched wells of Figure 4.

**Figure 4:**
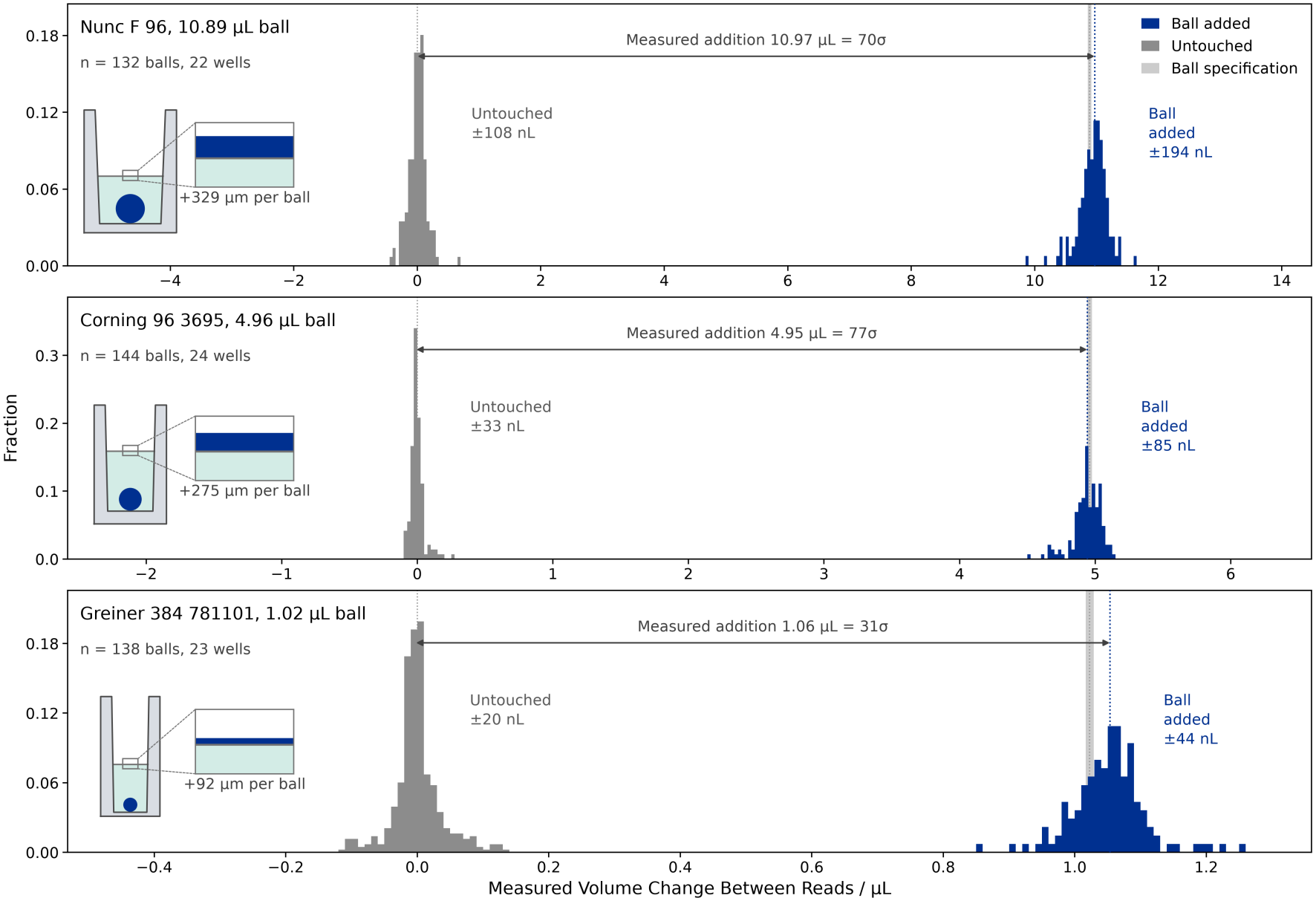
Single-ball additions resolved from the change between consecutive reads of the same well. Steel balls were added one per well before each read to some wells of plates prefilled with potassium phthalate buffer: Nunc 269620 (96-well), 150 µL, 2.75 mm balls; Corning 3695 (96-well half area), 100 µL, 2.12 mm; Greiner 781101 (384-well), 50 µL, 1.25 mm; 6 balls per well, 3 runs per plate type, the plate removed and reseated between reads. **Ball added** (navy): the measured volume change of a dosed well between consecutive reads (n = 132, 144 and 138 additions in 22, 24 and 23 wells, top to bottom). **Untouched** (gray): the change of an untouched well on the same plate over the same reads (n = 144, 144 and 432). Each histogram is normalized to its own total; bins 50, 25 and 10 nL. Changes are referenced to the mean change of the untouched wells at each read, each untouched well to the mean of the others. ±: robust standard deviation (1.4826 × median absolute deviation) of each population. Gray dotted lines: zero and the ball’s specified volume πd^3^/6; gray band: the supplier’s tolerance on ball volume (±29, ±18 and ±6 nL). Arrow: the measured addition, the median change of the dosed wells minus that of the untouched wells, ending at the dosed median (navy dotted line); σ: the root mean square of the two populations’ robust standard deviations. Mean error of a single addition against πd^3^/6: +48 nL (+0.44%), −21 nL (−0.43%) and +29 nL (+2.79%). Wells in which a ball was read before it had settled were excluded: 2 in Nunc, 1 in Greiner. **Insets:** the well in cross-section with its ball and the prefill, to scale from the manufacturer’s nominal dimensions, the surface drawn flat at the measured prefill elevation; beside it, magnified (window 1 mm tall in every row), the rise one ball’s volume produces over the nominal cross-section at the prefill level (329, 275 and 92 µm), computed from the geometry, not measured.

### Small volume additions

The difference between two reads of the same well cancels the well’s own geometry and the calibration’s offset, so small additions can be resolved below the absolute accuracy. This was tested with steel balls, whose volume follows from their specified diameter and is independent of the instrument and of the calibration (Figure 4). Balls were added one at a time to some wells of prefilled plates, with the plate removed and reseated for each addition; untouched wells on the same plate were the control. The measured addition, the median change of a dosed well between consecutive reads minus that of an untouched well, was 10.97 µL for 10.89 µL balls (Nunc 269620), 4.95 µL for 4.96 µL (Corning 3695) and 1.06 µL for 1.02 µL (Greiner 781101). The robust standard deviation was 194, 85 and 44 nL per addition, against 108, 33 and 20 nL for the untouched wells over the same reads, so the measured addition stood 70σ, 77σ and 31σ clear of the untouched wells, σ being the root mean square of the two robust standard deviations. The mean measured change of a dosed well, referenced to the untouched wells, differed from the ball volume by +0.44%, −0.43% and +2.79% respectively. All three offsets lie outside the supplier’s tolerance on ball volume; the Greiner 781101 offset, at +2.79%, is several times the others, and its cause was not identified. Taking the ball additions as the positive control and the untouched wells as the negative, the screening window coefficient Z′ [17] was 0.89, 0.91 and 0.74 for the three plate types (using ordinary standard deviations), all in the range that Zhang et al. class as an excellent assay: a single ball is discriminated from an untouched well on every plate type.

### Comparison with photometry

Every test above scores the calibration against gravimetry, the reference it was fitted to, so a systematic error in the gravimetric reference would pass unseen. Photometry never entered the calibration. A Nunc 269620 plate was filled in 8 steps with dilute food dye and read after each step on an absorbance plate reader and on the instrument (Figure 5). For each well, A490 was regressed on its meniscus elevation; across the 96 wells the slopes had a coefficient of variation of 0.19%, from −0.45% to +0.50% of their mean. Absorbance and meniscus elevation both depend on the liquid surface in the well, so the comparison is independent of the gravimetric reference but not of every effect the two optical methods share.

**Figure 5:**
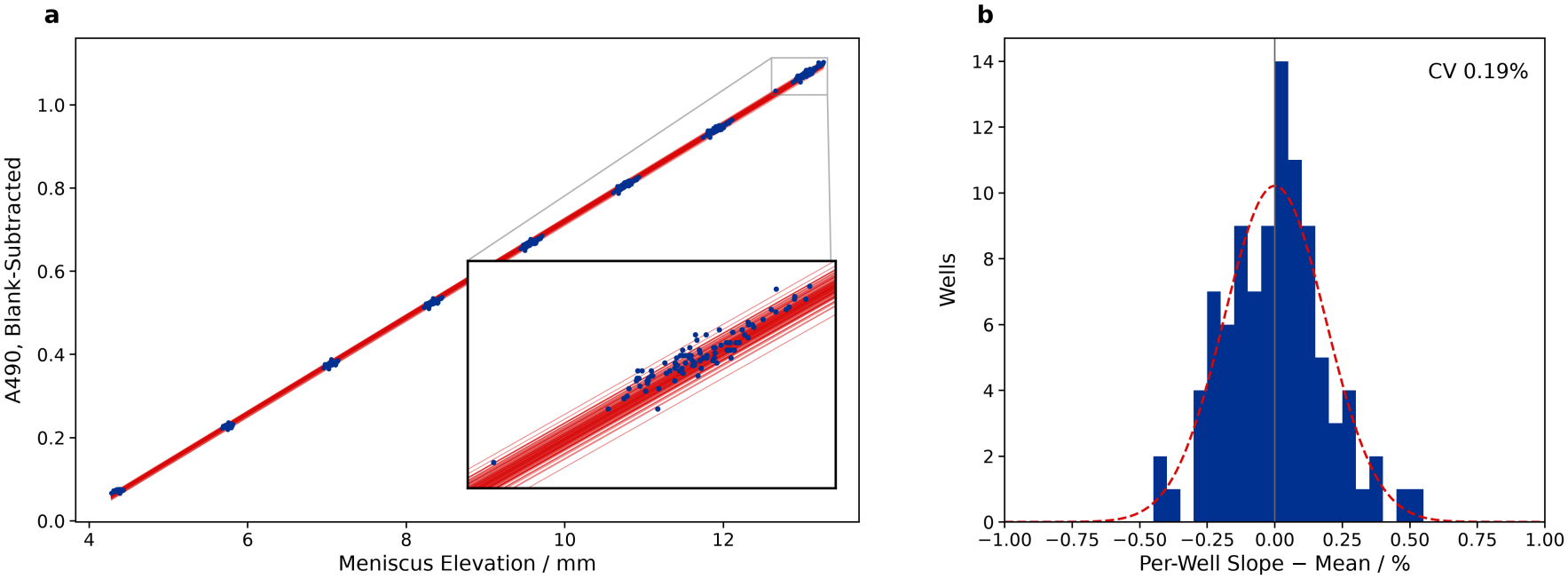
Meniscus elevation against photometry on every well of a Nunc 269620 plate, filled in 8 steps with dilute food coloring (see Methods) and read after each step on an absorbance plate reader at 490 nm and on the instrument. Absorbance is blank-subtracted per well against a separate empty plate. **(a)** A490 against meniscus elevation for all 768 reads (96 wells × 8 fills, navy), with each well’s own regression line (red), a linear summary of a slightly curved relationship common to all wells; inset: the final fill enlarged. **(b)** The 96 per-well slopes as % from their mean (0.116 mm⁻¹), with a Gaussian of their mean and standard deviation (dashed): CV 0.19%, range −0.45% to +0.50%. No wells or measurements were excluded and no correction was applied.

### Elevation against a fused quartz reference plate

The fused quartz verification plate carries a reference elevation at each of its 96 positions. Read dry, it involves no liquid, balance, density or calibration, so it tests the elevation reading alone (Figure 6). Over 240 reads on 70 days between 2026-02-22 and 2026-12-03, the plate-mean error was +0.05 µm with a standard deviation of 3.9 µm, and no read’s plate-mean error exceeded 10.3 µm in magnitude. Within a read, the error varied across positions with a median standard deviation of 11.1 µm.

**Figure 6:**
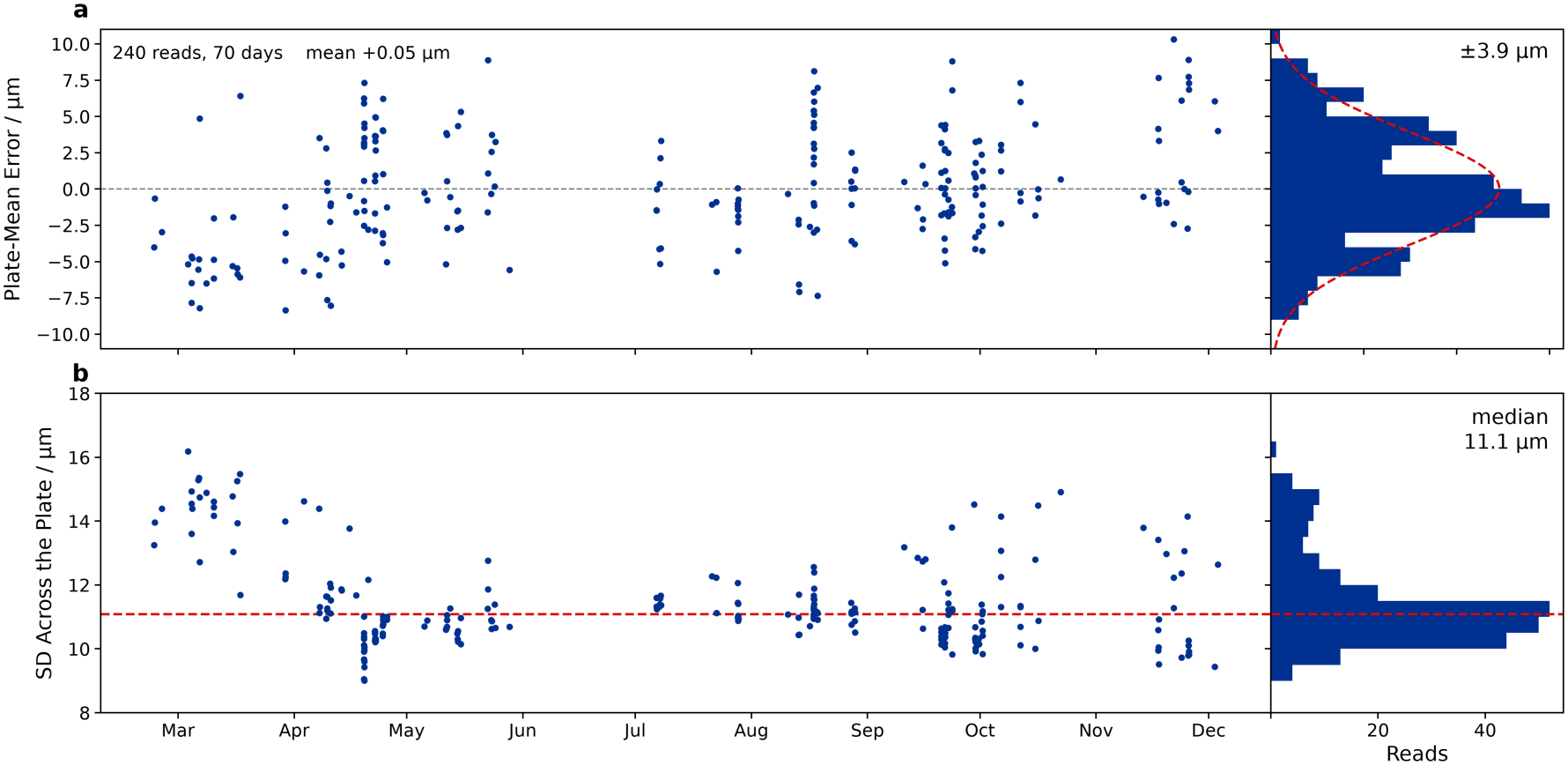
Dry reads of the fused quartz verification plate against the reference elevations of its top surface at its 96 positions: 240 reads on 70 measurement days from 2026-02-22 to 2026-12-03. Error is measured minus reference elevation, in µm. **(a)** Plate-mean error of every read against its date, with a histogram of all reads and a Gaussian of their mean and standard deviation (dashed); the ± value is that standard deviation. **(b)** Standard deviation of the error across the 96 positions within each read, with its histogram; dashed, the median (11.1 µm).

## Discussion

### What the accuracy numbers mean

A calibration built on other plates of the same type and liquid predicted every held-out level to within ±1% of its gravimetric volume, the largest deviation 0.57% (Figure 1). The error is mostly a constant offset per plate, between −0.35% and +0.46%, not scatter along the curve. That offset is what a user of one shared calibration should expect on a new plate. A recent review noted that differences between the plate measured and the plate used for calibration add uncertainty to methods of this kind [3]; the held-out plate test measures that uncertainty directly. Because the reference is the mass of the whole plate, these data cannot say how much of the offset belongs to the plate and how much to how that plate was filled and weighed, so the figure is an upper bound on the instrument’s contribution rather than a measurement of it. The verification plate measures that contribution directly (Figure 6). Its largest plate-mean error, 10.3 µm, corresponds at half fill to 0.18% of the volume of a Nunc 269620 well and 0.18% of a Greiner 781101 well, and a typical read to about 0.07%, so the plate-to-plate offsets above belong mostly to the plates and to how they were filled and weighed. The same reads put the instrument’s own well-to-well spread at a plate-wide coefficient of variation of 0.19% (Nunc 269620) and 0.20% (Greiner 781101) at half fill, and 0.28% in the worst read.

### Precision and the plate as a whole

A single read of a well has a robust standard deviation of 25 nL on the 96-well plate, 9.5 nL on the 384-well plate and 4.7 nL on the 1536-well plate with the plate left in place (Figure 3), and part of that is common to every well in the same read. Anything common to the plate cancels when wells are compared with each other in the same read, and when a measured change is referenced to untouched wells on the same plate. That reference is what makes small additions measurable after the plate has been removed and reseated: referenced to untouched wells on the same plate, a single ball of 1.02 to 10.89 µL was resolved with a robust standard deviation of 44 to 194 nL per addition, and the measured addition stood 31σ to 77σ clear of the untouched wells (Figure 4). Without that reference, every addition would have read low by the volume the plate lost between reads. A differential measurement of this kind does not depend on the calibration’s offset at all, and on its slope only locally: on the plate type of Figure 1 its spread per addition, 194 nL, is well below the plate-to-plate offsets that limit an absolute reading of a new plate.

### A reference the calibration never saw

Every gravimetric test scores the calibration against the reference it was fitted to, so a systematic error in that reference would go unseen. Photometry shares neither the balance nor the liquid’s density, and the per-well slopes against it agreed to a coefficient of variation of 0.19% (Figure 5). The two optical methods are not wholly independent: both respond to the liquid surface in the well. What the comparison establishes is that the instrument ranks and spaces the wells of a plate the same way an independent method does, well by well.

### Limitations

The calibration and its held-out tests shown here cover one plate type in one buffer to illustrate the procedure, and the photometric comparison covers a single plate. All measurements were made on one instrument, except the precision series, which were read on two others, each plate on one of them, so the results do not characterize the variation between instruments of the same design.

## Supporting information

Supplementary Figures S1 to S3: calibration procedure and FRESH tests

## Acknowledgements

The authors thank Cody Wold for building the instruments, and Rita Vicaire (The Robot Whisperer LLC) for the loan of the Multidrop dispenser, the balance and the absorbance plate reader, and for feedback on liquid handling observations.

## Declaration of generative AI

During the preparation of this work the authors used Claude (Anthropic) to draft and edit text, to write and review the analysis and figure-generation code, and to check citations against the reference list. After using this tool, the authors reviewed and edited the content as needed and take full responsibility for the content of the publication.

## Data availability

The research data is confidential. Calibration results for further plate types and liquids, obtained with the same procedure, are summarized at https://www.meniscense.com/performance.

