## Supplementary Figures S1 to S3: calibration procedure and FRESH tests for "Meniscus elevation measurement of volumes in microplates: accuracy and precision"

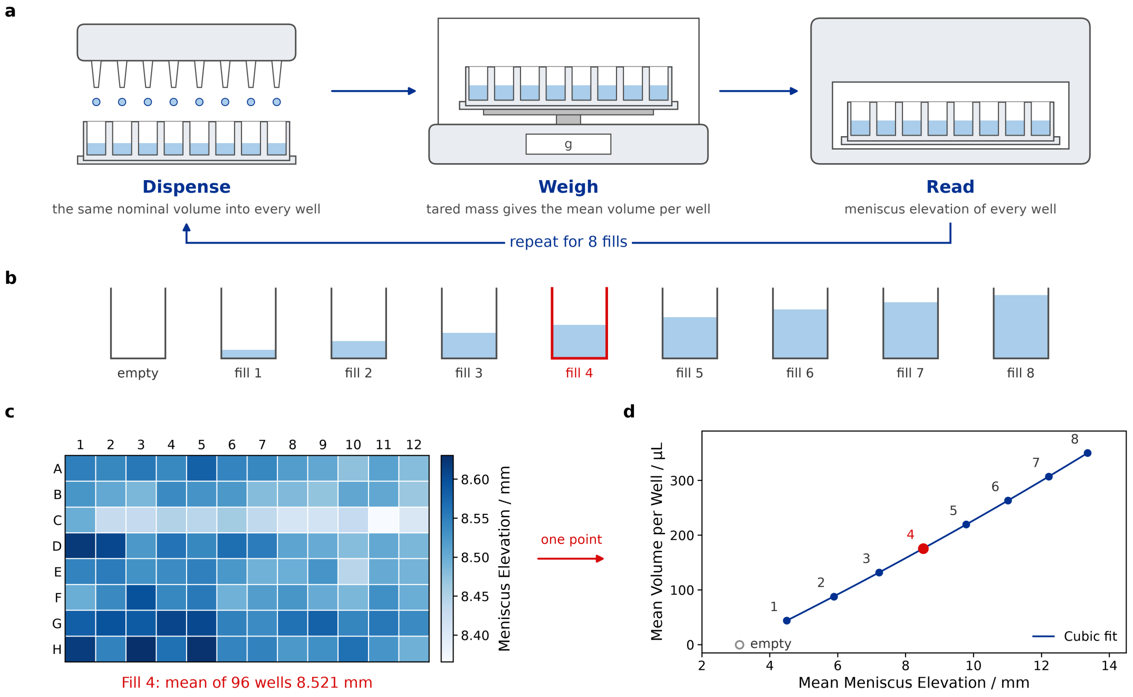



*Figure S1. Calibration of one plate type and liquid, shown for plate 1 of Figure 1 of the main text. **(a)** The empty plate is weighed and read; liquid is then dispensed into every well, and the plate weighed and read again, for eight fills. **(b)** The wells at each reading; fill heights are to scale, from the plate-mean elevations, and the surfaces are drawn flat for simplicity. **(c)** Meniscus elevation of every well at fill 4. **(d)** Mean volume per well, from the tared mass, against mean elevation; each reading gives one point. Line: cubic fit to all fills, without the empty plate (open marker), for illustration; the calibrations in Figure 1 are fitted only to readings at or above 5.0 mm.*

### FRESH and FRESH$^2$ tests

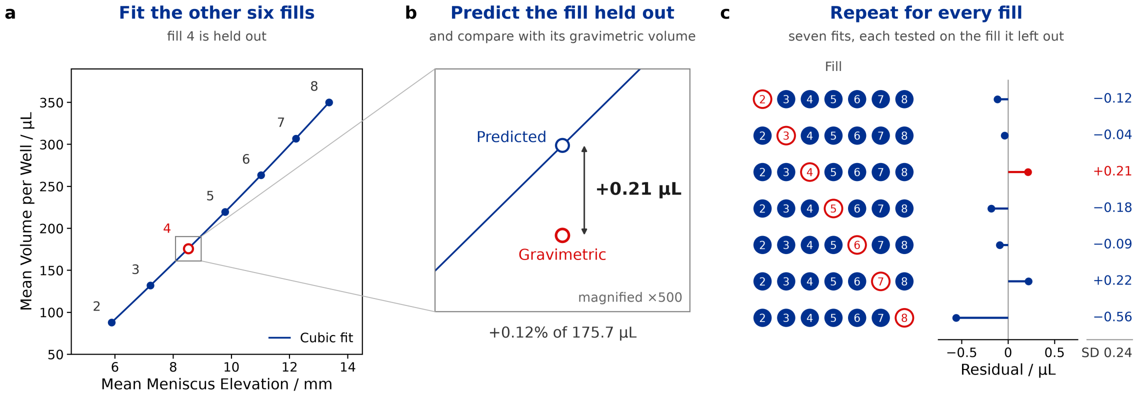



*Figure S2. The FRESH test (Fit Reapplied to Excluded, Separate, Held-out data), shown for plate 1 of Figure 1 of the main text; fills are numbered as in Figure S1. As in Figure 1, only fills at or above a meniscus elevation of 5.0 mm are used, which leaves out fill 1. **(a)** One fill, here fill 4, is held out and a cubic is fitted to the other six. **(b)** The fit predicts the volume of the held-out fill from its elevation; the residual is predicted minus gravimetric volume. Both axes of (a) are magnified by the same factor. **(c)** Each fill is held out in turn (open red circle) and its residual plotted. The lowest and highest fills are extrapolations once held out. SD: population standard deviation of the seven residuals.*

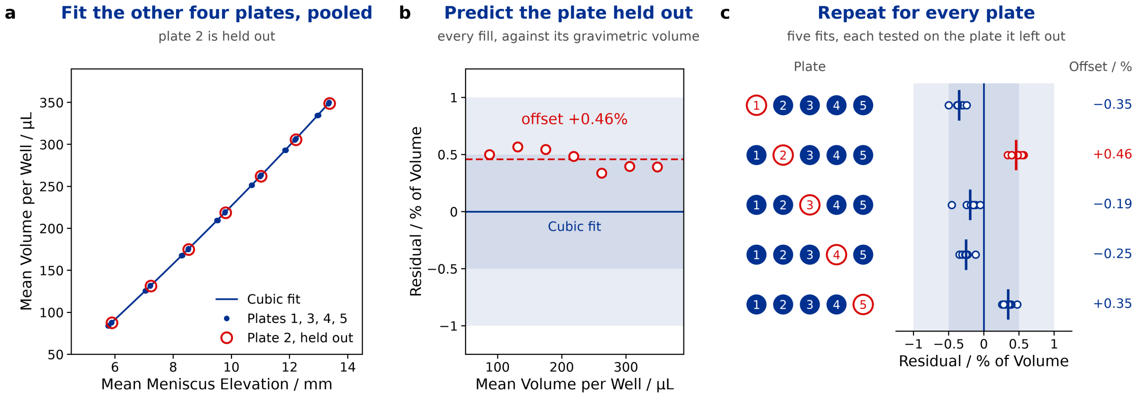



*Figure S3. The FRESH$^2$ test, for the five plates of Figure 1 of the main text. As there, only fills at or above a meniscus elevation of 5.0 mm are used. **(a)** One plate is held out, here plate 2, which has the largest offset, and one cubic is fitted to the 28 points of the other four. **(b)** Residuals of the held-out plate, predicted minus gravimetric volume, in percent of the gravimetric volume. Dashed line: their mean, the plate’s offset. **(c)** Each plate is held out in turn (open red circle); points are its fills, the vertical bar its offset. Shading in (b) and (c): ±1% and ±0.5% of volume.*
